# SARS-CoV-2 Orf6 self-assembly creates a multivalent scaffold for immune evasion

**DOI:** 10.64898/2026.11.29.769968

**Authors:** Tinghan Li, Lei Wang, Jiayuan Tang, Huabin Tian, Anqi Wang, Hangtian Guo, Yibo Wen, Yang Wang, Jialu Shi, Chuxuan Li, Hin Chu, Xiaoyun Ji

## Abstract

SARS-CoV-2 Orf6 inhibits antiviral signaling through a C-terminal motif that engages the Rae1–Nup98 complex, yet the structural organization and functional contribution of its N-terminal region remain unclear. Here we show that the Orf6 N-terminal region drives self-assembly and is required for full immune-antagonistic activity. A crystal structure reveals a tetrameric N-terminal core stabilized by hydrophobic α-helical interfaces. Biochemical and imaging analyses further support the formation of higher-order assemblies. Disrupting N-terminal self-assembly impaired Orf6-mediated suppression of interferon-stimulated gene expression and STAT1 nuclear translocation, whereas heterologous dimerization partially restored activity. Recombinant SARS-CoV-2 carrying N-terminal Orf6 truncations showed reduced replication in the nasal turbinates of infected hamsters. Thus, our findings identify N-terminal self-assembly as a structural determinant of Orf6 immune antagonism and establish a functional link between Orf6 oligomeric organization and antiviral signaling suppression.

## Introduction

Potent suppression of type I interferon (IFN) responses is a defining feature of SARS-CoV-2 pathogenesis (1). This suppression leads to delayed IFN signaling and prolonged proinflammatory cytokine production, which are clinical hallmarks of severe coronavirus disease 2019 (COVID-19) and hyperinflammation (2, 3). Among the SARS-CoV-2 proteome, the accessory protein Orf6 stands out as one of the most potent antagonists of type I IFN signaling and has been linked to cytotoxicity, impaired innate immune activation and viral fitness (4–12). Orf6 is also under strong functional constraint during within-host evolution (13, 14). Yet how this small protein is molecularly organized to exert potent and pleiotropic effects on host antiviral defense remains unresolved.

Orf6 is a 61-amino-acid protein uniquely encoded by the *Sarbecovirus* subgenus, with a hydrophobic N-terminal domain (NTD) and a flexible, acidic C-terminal tail (CTT). The CTT binds the Rae1–Nup98 complex at the nuclear pore complex (NPC), blocking nuclear import of transcription factors including STAT1 and IRF3 and inhibiting host mRNA export (4–6, 8, 9). This strategy is also used by other viral proteins, such as vesicular stomatitis virus (VSV) M and Kaposi’s sarcoma-associated herpesvirus (KSHV) Orf10 (6, 15–18). Structural studies from our group and others revealed how the Orf6 CTT engages Rae1–Nup98 and occludes the mRNA export pathway (16, 18). However, this C-terminal interaction does not fully explain Orf6 function. N-terminal deletions significantly impair Orf6-mediated blockade of nuclear transport (19), whereas its amphipathic N-terminal helices have also been linked to membrane-associated organelle remodeling and virus production (20). These observations indicate that the NTD is not merely a passive membrane anchor, but provides an additional structural determinant of Orf6 activity.

How Orf6 is structurally organized beyond its well-characterized C-terminal interaction with Rae1–Nup98 remains unclear. Recent NMR and molecular dynamics (MD) studies proposed a monotopic membrane topology in which Orf6 forms antiparallel dimers in lipid bilayers (21). Meanwhile, high-speed atomic force microscopy identified that amyloidogenic sequences within Orf6 drive hydrophobically stabilized ellipsoidal oligomers and protofilament-like assemblies (22). These studies point to an intrinsic assembly propensity of Orf6, but neither model defines a high-resolution architecture or establishes how Orf6 assembly contributes to immune antagonism.

Here we identify N-terminal self-assembly as a structural mechanism required for full Orf6 immune-antagonistic activity. A crystal structure of a full-length Orf6 construct reveals an ordered N-terminal tetrameric core and a flexible C-terminal region. Structure-guided mutagenesis, negative-stain electron microscopy, molecular docking, and MD simulations further support a model in which exposed hydrophobic surfaces promote higher-order Orf6 assembly. Functionally, disrupting N-terminal assembly weakens Orf6-mediated suppression of interferon-stimulated gene expression and STAT1 nuclear translocation, whereas heterologous dimerization partially restores inhibition. Recombinant SARS-CoV-2 carrying N-terminal Orf6 truncations also replicated less efficiently than the wild-type virus in nasal turbinates of infected hamsters. Together, these findings support a model in which Orf6 self-assembly organizes its C-terminal host-binding motifs into a multivalent scaffold that potentiates immune antagonism and contributes to tissue-specific viral replication phenotypes.

## Results

### SARS-CoV-2 Orf6 forms heterogeneous oligomers in the cytosol

To characterize the subcellular distribution and oligomeric state of SARS-CoV-2 Orf6, we expressed FLAG-tagged full-length Orf6 protein in HEK-293T cells. Western blot analysis indicated that ectopically expressed Orf6 was present in both membrane and cytosolic fractions (Fig. 1*A*). Notably, using native polyacrylamide gel electrophoresis (Native-PAGE) under identical n-dodecyl-β-D-maltoside (DDM) concentration, we observed that cytosolic Orf6 formed high-molecular-weight (HMW) oligomers, whereas the membrane-associated Orf6 migrated to a lower position, suggesting distinct assembly states or interaction modes in these environments (Fig. 1*B*). Increasing DDM concentrations progressively dissociated Orf6 assemblies (Fig. 1*C*), indicating that they are stabilized mainly by hydrophobic interactions (23). Orf6 existed in a dynamic equilibrium among various oligomeric states, with a preferential assembly into an apparent ∼440 kDa species (∼50-mer assemblies; monomer mass: 8.5 kDa) under 0.1% DDM (Fig. 1*C*, lane 2). Furthermore, in-cell chemical crosslinking with varying concentrations of disuccinimidyl suberate (DSS) confirmed the presence of Orf6 dimers, trimers, tetramers, and diffuse higher-order oligomers (Fig. 1*D*).

**Figure 1.**
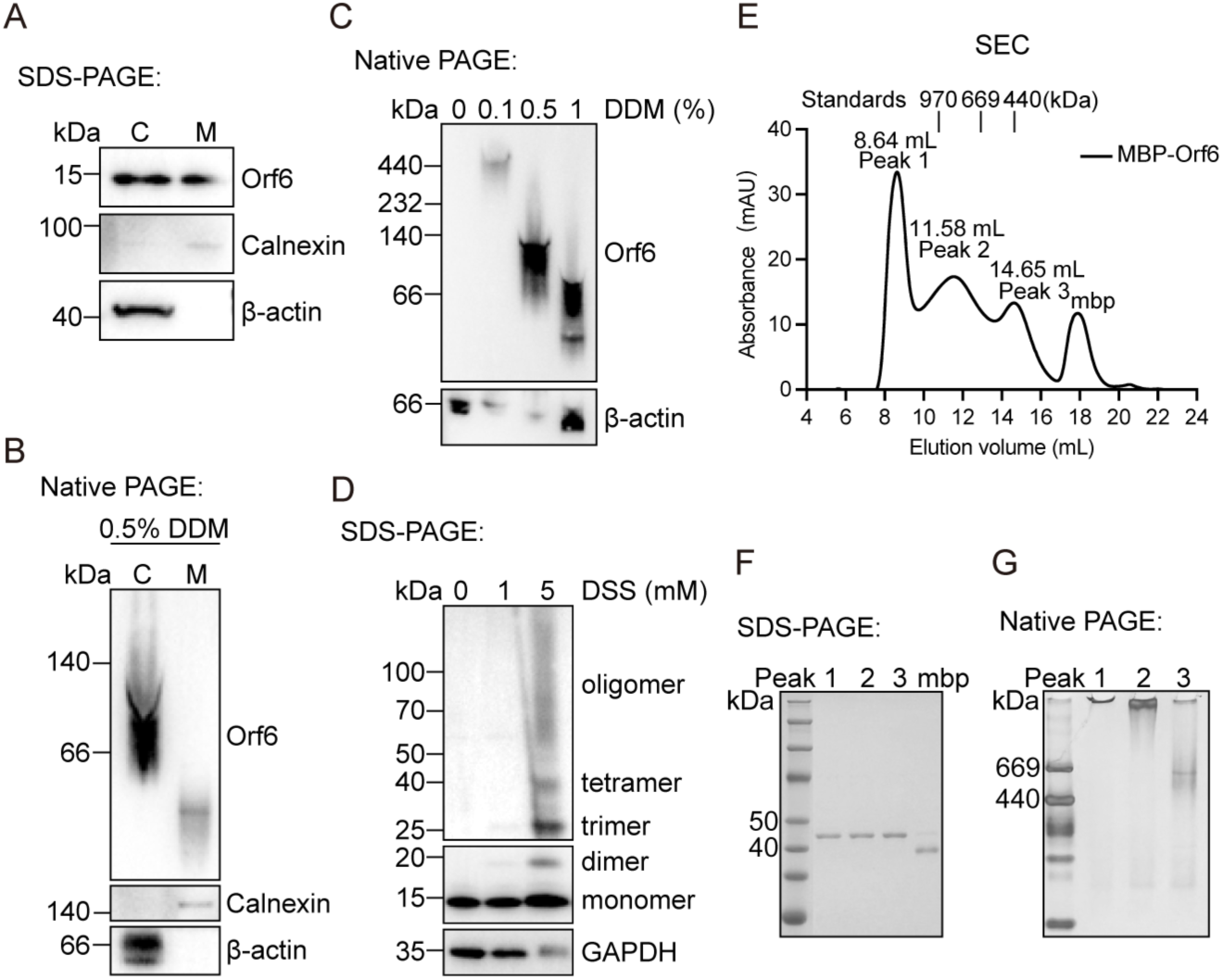
Cytosolic Orf6 forms heterogeneous oligomers. (A) Subcellular localization of Orf6. Lysates from HEK-293T cells transfected with a vector for the expression of FLAG-tagged Orf6 were fractionated into cytosolic and membrane components (indicated as C and M, respectively) and analyzed by immunoblotting. (B) Distinct assembly states of cytosolic and membrane-associated Orf6. The cytosolic and membrane fractions (labeled C and M, respectively) were treated with 0.5% DDM, separated by Native-PAGE, and analyzed by immunoblotting. (C) Detergent-dependent dissociation of cytosolic Orf6 oligomers. Clarified lysates from Orf6-expressing HEK-293T cells were treated with increasing concentrations of DDM, separated by Native-PAGE, and analyzed by immunoblotting. (D) In-cell crosslinking analysis of Orf6 oligomerization. HEK-293T cells expressing FLAG-tagged Orf6 were treated with increasing concentrations of DSS and analyzed by immunoblotting. (E) Size-exclusion chromatogram of purified recombinant MBP-tagged full-length Orf6, which eluted in three peaks at volumes of 8.64, 11.58, and 14.65 mL. (F and G) SDS–PAGE (F) and Native-PAGE (G) analyses of SEC fractions corresponding to the peaks shown in (E).

Sequence analysis across *Sarbecovirus* revealed that the N-terminal 19 residues of Orf6 exhibit more than 85% conservation (*SI Appendix*, Fig. S1), suggesting their functional importance. Given the N-terminal hydrophobicity of Orf6 (residues 1–40) and the acidic C-terminus (residues 53–61) (*SI Appendix*, Fig. S1), we hypothesized that the hydrophobic N-terminal region may contribute to Orf6 self-assembly. Due to its intrinsic hydrophobicity, Orf6 exhibited low expression yields and insolubility in heterologous systems. Fusing maltose-binding protein (MBP) to the N-terminus improved both the expression and solubility of Orf6 from *E. coli*. Size-exclusion chromatography (SEC) analysis of full-length MBP-Orf6 showed elution in the void volume as well as in peaks corresponding to ∼440 kDa to ∼970 kDa (Fig. 1 *E* and *F*). Accounting for the MBP tag (∼42 kDa), these species correspond to approximately ∼8 to ∼20-mer assemblies, reflecting a conserved tendency for higher-order oligomerization albeit with different stoichiometric distributions compared to the tag-free protein (Fig. 1*C*). Native-PAGE also detected assemblies larger than 440 kDa (Fig. 1*G*), consistent with the oligomerization in cells. Negative-stain electron microscopy (EM) further revealed rod-shaped particles of variable lengths (*SI Appendix*, Fig. S2), and two-dimensional classification confirmed populations with varying degrees of polymerization, correlating with SEC elution profiles (Fig. 1*E*). These results collectively demonstrate that Orf6 has an intrinsic propensity to form heterogeneous higher-order assemblies, likely through hydrophobic interactions involving its N-terminal region.

### Crystal structure of MBP-Orf6 (T10A) reveals a tetrameric N-terminal assembly core

To elucidate the structural basis of Orf6 oligomerization, we aimed to determine its crystal structure. Initial crystallization trials with wild-type MBP-Orf6 were hindered by sample heterogeneity. To improve homogeneity, we performed alanine-scanning mutagenesis across residues 1–21 of Orf6 and expressed the variants in *E. coli* as N-terminal MBP fusions. Through this screening, we identified a single-point mutant, T10A, that markedly enhanced sample homogeneity (Fig. 2*A*). SEC showed that MBP-Orf6 (T10A) eluted as a single peak at 15.7 mL, corresponding to an apparent molecular mass of ∼200 kDa. Analytical ultracentrifugation (AUC) and Native-PAGE confirmed that purified MBP-Orf6 (T10A) formed a tetramer in solution, with a theoretical molecular mass of 177 kDa (monomer mass: 47.6 kDa) (Fig. 2 *B* and *C*).

**Figure 2.**
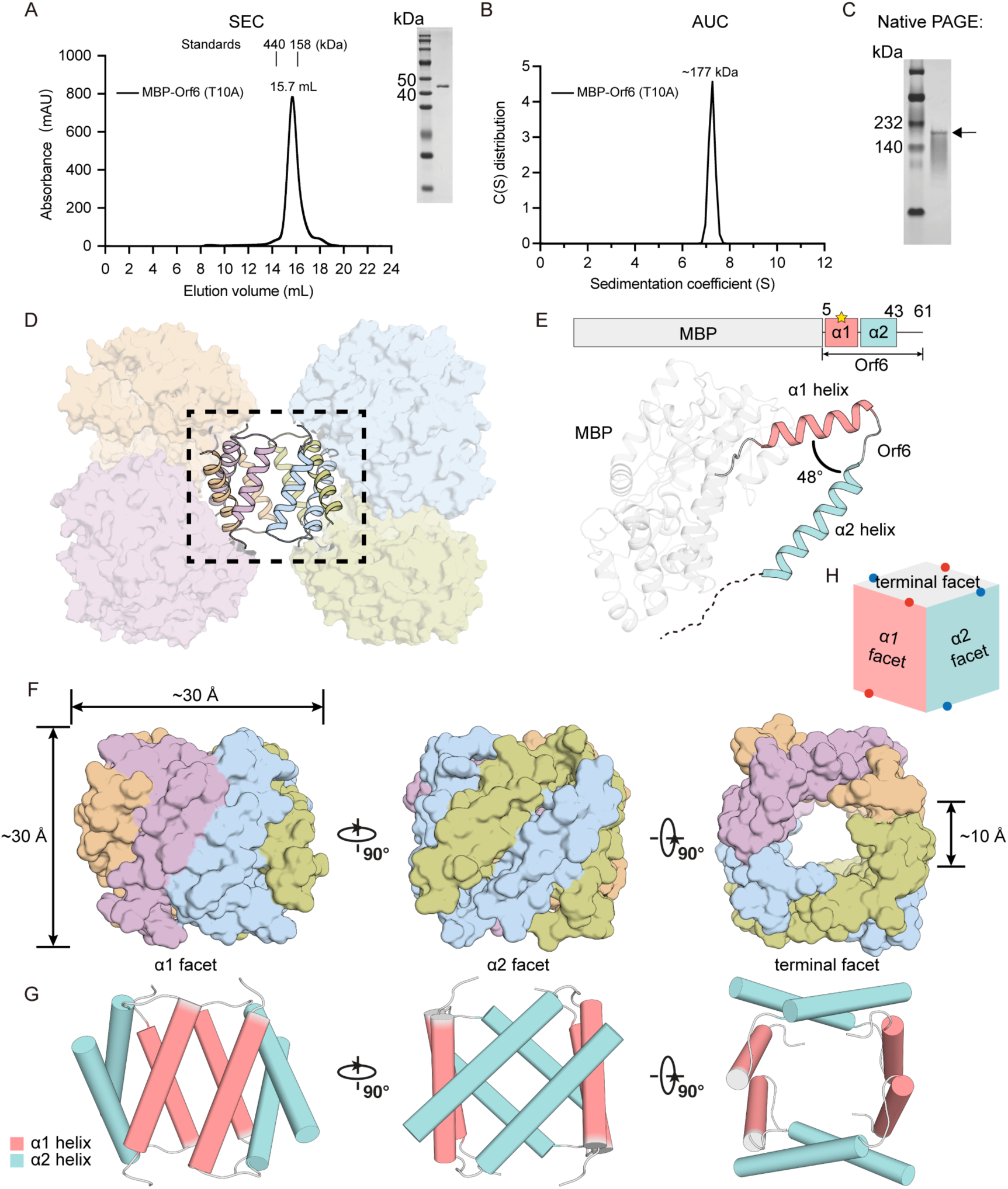
Crystal structure and tetrameric architecture of the Orf6 N-terminal domain. (A) Left: size-exclusion chromatogram of purified recombinant MBP-tagged full-length Orf6 (T10A), eluted at a peak volume of 15.7 mL. Right: protein purity analyzed by SDS-PAGE. (B) Analytical ultracentrifugation (AUC) analysis of MBP-Orf6 (T10A), showing molecular mass distributions with the calculated molecular masses at the peak positions. (C) Native-PAGE analysis of MBP-Orf6 (T10A). (D) Crystal structure of MBP-Orf6 (T10A), with each protomer shown in a different color. (E) Top: Schematic representation of the MBP-Orf6 (T10A) construct, highlighting the T10A substitution (yellow star). Bottom: Detailed view of a single MBP-Orf6 (T10A) protomer, with Orf6 α1 and α2 helices colored red and blue, respectively. Residues 44–61 are indicated by a dashed line. (F) Orthogonal views of the D2-symmetric Orf6 tetramer in surface representation. (G) Atomic model of the Orf6 tetramer, shown from the same orientations as in (F), with subunit coloring matching that in (E). (H) Schematic representation of the Orf6 tetramer, with red and blue dots representing the N- and C-termini of Orf6, respectively, and the same color scheme as in (G).

Crystals of MBP-Orf6 (T10A) belonged to space group *P*2_1_, and contained eight molecules per asymmetric unit (*SI Appendix*, Table S1). These molecules were arranged as two nearly identical tetramers with non-crystallographic D_2_ symmetry (protomer RMSD: 1.0 Å), supporting the tetramer as a biologically relevant entity (Fig. 2*D*). Well-defined electron density was observed for Orf6 residues 1–43, revealing two α-helices: α1 (residues 5–19) and α2 (residues 24–43), arranged at a 48° interhelical angle (Fig. 2*E*). The CTT (residues 44–61) was disordered and not modeled.

The D_2_-symmetric tetramer adopts an approximately cubic architecture, measuring about 30 Å per side, with a central hollow channel ∼10 Å in diameter (Fig. 2*F*). Assembly follows a hierarchical mechanism: two monomers first associate via intertwined α1-α2 and α2-α2 interactions to form a dimer, and two dimers then assemble antiparallelly through α1-α1 contacts. This arrangement positions all α-helices vertically along the four side facets, generating two distinct types of opposing faces (Fig. 2 *G* and *H*): **α1-facets** formed by two antiparallel α1-helices from distinct dimers, and **α2-facets** composed of two crossed α2-helices from the same dimer.

The apical and basal planes constitute **terminal facets** devoid of helical structures, exclusively housing the protein termini along their perimeters with identical spatial exposure. Three orthogonal 2-fold symmetry axes position all four C-termini equivalently at the perimeters (Fig. 2*H*), suggesting uniform accessibility for host-factor binding. Given the symmetric and compact nature of the crystallographic tetramer, it may serve as a fundamental building block for the higher-order oligomers observed in solution and in cells (Fig. 1 *C* and *G*).

### Hydrophobic interfaces drive Orf6 tetramerization and higher-order assembly

Analysis of the tetramer revealed three distinct hydrophobic interfaces formed by the α1 and α2 helices (Fig. 3 *A*–*E*). The **α1-α1 interface** drives dimer-of-dimers association through a zipper-like packing of residues Q8, I11, A12, L15, and M19, burying ∼788 Å² of solvent-accessible surface area per dimer-dimer contact calculated by the PISA server (Fig. 3*B*). Although Q8 is polar, its aliphatic portion participates in van der Waals contacts with M19. Dimerization is mediated by two complementary interfaces: the **α1-α2 interface** involves close packing between V9 from α1-helix and L35 from α2-helix (Fig. 3*C*), whereas the **α2-α2 interface** is stabilized by a hydrophobic cluster of I32, L35, and I36 (Fig. 3*D*). The **α1-α2** and **α2-α2 interfaces** bury ∼934 Å² and create an integrated dimerization framework. Together, this organization establishes a tetrameric architecture in which α1–α2 and α2–α2 contacts stabilize the dimers and α1–α1 contacts couple the two dimers (Fig. 3*E*).

**Figure 3.**
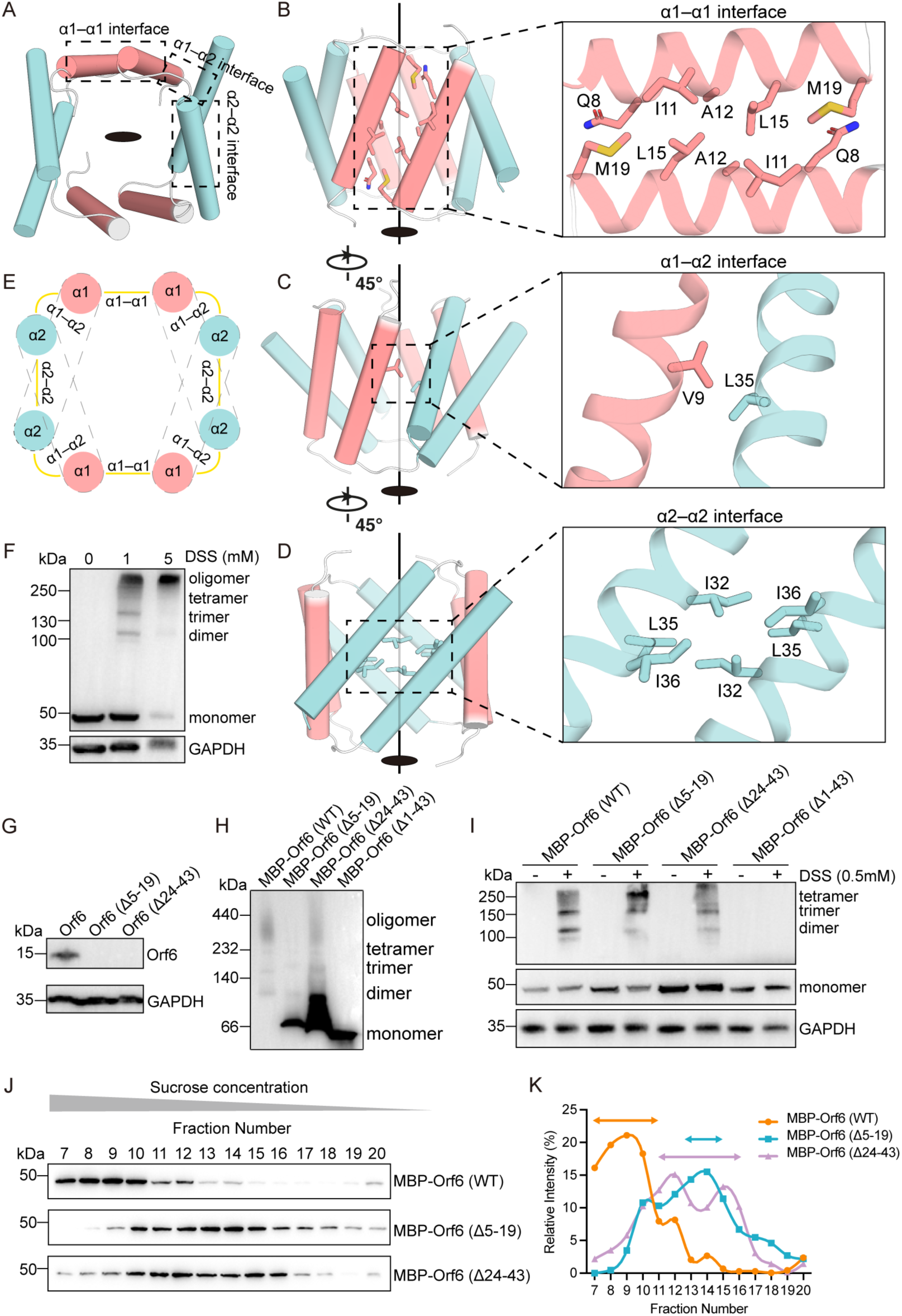
Hydrophobic α-helical interfaces drive Orf6 self-assembly. (A) Cartoon representation of the Orf6 tetramer (using the same color scheme as in Fig. 2G), highlighting the three distinct interaction interfaces involved in oligomerization. A black oval indicates a two-fold symmetry axis. (B to D) Close-up views of the three interaction interfaces: the α1–α1 interface (B), the α1–α2 interface (C), and the α2–α2 interface (D). The central black oval and line represent the two-fold symmetry axis perpendicular to the view. Key residues are shown as sticks. (E) Schematic representation of the tetrameric assembly in the same orientation as in (A). α1 and α2 helices are shown as circles using the same color scheme as the structure. Yellow lines indicate intermolecular helix–helix interfaces, whereas dashed lines connect α1 and α2 helices within the same protomer. The α1–α2 and α2–α2 interfaces stabilize each dimer, while the α1–α1 interface connects the two dimers to form the tetramer. (F) Oligomerization state of MBP-Orf6 analyzed by DSS crosslinking. HEK-293T cells expressing MBP-tagged Orf6-FLAG were treated with 0, 1, or 5 mM DSS for 30 min, followed by immunoblotting. (G) Immunoblot of lysates prepared 24 h post-transfection with WT Orf6, Orf6 (Δ5–19), or Orf6 (Δ24–43). (H) Lysates from HEK-293T cells expressing FLAG-tagged MBP-Orf6, MBP-Orf6 (Δ5–19), MBP-Orf6 (Δ24–43), and MBP-Orf6 (Δ1–43) were separated by Native-PAGE and analyzed by immunoblotting. (I) Oligomerization states of MBP-Orf6 and its truncation mutants analyzed by DSS crosslinking. HEK-293T cells expressing FLAG-tagged MBP-Orf6, MBP-Orf6 (Δ5–19), MBP-Orf6 (Δ24–43), or MBP-Orf6 (Δ1–43) were treated with 0, 1, or 5 mM DSS for 30 min, followed by immunoblotting. (J) Immunoblot analysis of MBP-Orf6, MBP-Orf6 (Δ5–19) and MBP-Orf6 (Δ24– 43) across sucrose gradient fractions. Cell lysates were separated on a 5–30% linear sucrose gradient by ultracentrifugation (33,000 r.p.m., 18 h) and fractionated from bottom to top. Fractions 7–20 were analyzed by Western blot. (K) Quantification of the protein distribution across the gradient. The relative intensity of each fraction was normalized to the total protein signal of all fractions. Data are representative of two independent experiments.

Although the crystal structure analysis revealed a D_2_-symmetric tetramer as an assembly unit, in-cell DSS crosslinking of MBP-Orf6 detected dimers, trimers, tetramers, and diffuse higher-order oligomers (Fig. 3*F*), consistent with FLAG-Orf6 expressed in cells (Fig. 1*D*). The presence of these intermediate and higher-order species, which are not readily captured in the crystal lattice, implies that while the tetramer represents a well-defined structural module, Orf6 can further populate heterogeneous higher-order assemblies in cells.

To dissect the contributions of the two N-terminal helices in Orf6 oligomerization, we generated Δ5–19 (α1-helix deletion), Δ24–43 (α2-helix deletion), and Δ1–43 (complete N-terminal domain deletion) mutants. Notably, these truncations were undetectable by Western blot when expressed alone in HEK-293T cells, suggesting that the N-terminal helices are vital for protein stability (Fig. 3*G*). Fusion to an N-terminal MBP tag restored their expression and allowed analysis of oligomerization. Native-PAGE revealed that MBP-Orf6 (Δ5–19) and MBP-Orf6 (Δ24–43) predominantly migrated as monomers but retained weak oligomerization capacity (Fig. 3*H*, lane 1–3). Consistently, in-cell DSS crosslinking captured dimers, trimers, and occasional tetramers for both truncations (Fig. 3*I*, lanes 1–6). Sucrose gradient sedimentation further showed that both truncations shifted toward lighter fractions (fractions 10–16) relative to wild-type MBP-Orf6 (fractions 7–10), with Δ5–19 showing a stronger assembly defect than Δ24–43 (Fig. 3 *J* and *K*). In contrast, MBP-Orf6 (Δ1–43) migrated exclusively as a monomer and produced no detectable crosslinked oligomers, indicating a complete loss of self-assembly (Fig. 3 *H* and *I*). Together, these results show that although α1 and α2 can each support limited self-association, both helices are required for efficient higher-order Orf6 assembly, with α1 making the stronger contribution.

### Exposed hydrophobic surfaces promote higher-order Orf6 assembly

The crystal structure provides a basis for understanding how the two amphipathic helices of Orf6 support its self-assembly (*SI Appendix*, Fig. S3*A*). Although many hydrophobic residues are buried within the α1-α1, α1-α2, and α2-α2 interfaces, distinct solvent-exposed hydrophobic patches remain on both the α1-facet (F7, I11, I14, I17, I18) and the α2-facet (I26, L29, I33, I37, L40), forming contiguous hydrophobic surfaces (*SI Appendix*, Fig. S3*B*). These patches provide a possible structural basis for the detergent-sensitive of higher-order oligomerization of Orf6 observed in cells (Fig. 1*C*).

Since wild-type Orf6 forms heterogeneous HMW assemblies that are unsuitable for high-resolution structural determination, we employed molecular docking to define how tetramers might further associate. A wild-type Orf6 tetramer model was generated by restoring T10. The top-ranking docking results predicted two dominant assembly modes: linear stacking of α1-facets and helical packing with ∼60–90° rotation between adjacent tetramers (Fig. 4*A* and *SI Appendix*, Fig. S3 *C* and *D*). Notably, all productive models identified the α1-facet as the primary inter-tetramer interface, while α2-facets remained solvent-exposed.

**Figure 4.**
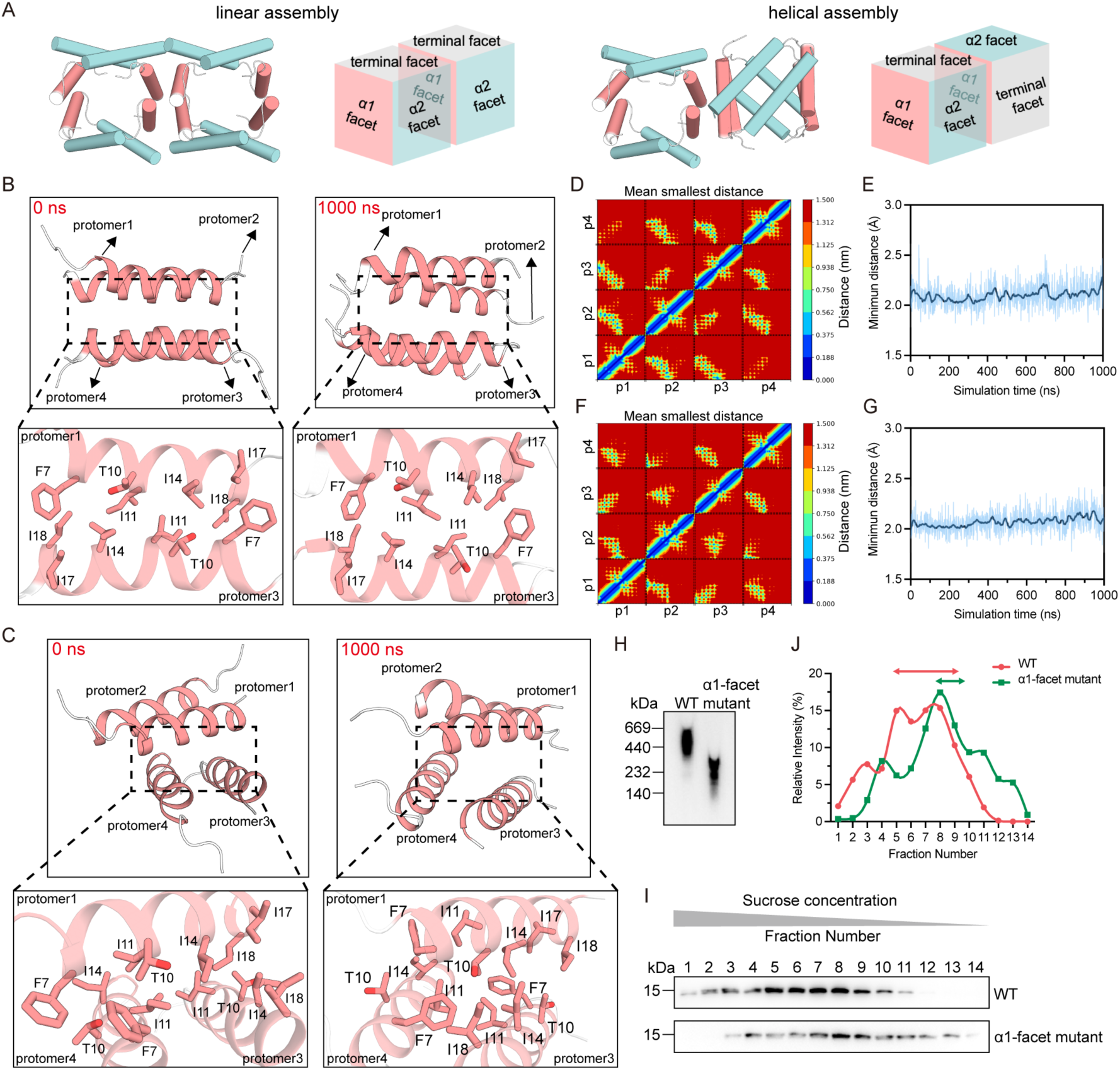
The α1 hydrophobic facet contributes to higher-order Orf6 assembly. (A) Two higher-order assembly models of Orf6 predicted by HDOCK using the Orf6 tetramer as the ligand under default parameters: a linear arrangement (left two) and a helical arrangement (right two), shown as atomic models and schematic cartoons. (B and C) Close-up views of the α1 facets between adjacent tetramers in the linear (B) and helical (C) assemblies, shown at the start (0 ns) and end (1000 ns) of molecular dynamics simulations. Key hydrophobic residues are shown as sticks. (D and F) Mean smallest-distance contact maps for residues 1–43 of Orf6 tetramers in the linear (D) and helical (F) assemblies, calculated over the final 600 ns of the MD trajectory. p1–p4 correspond to protomer 1–4 as labeled in B and C. (E and G) Time-dependent calculations of the minimum atomic distances between α1-facet hydrophobic residues (F7, T10, I11, I14, I17 and I18) across interacting protomers during the 1000 ns MD simulations, shown for the linear (E) and helical (G) assemblies. Distances were calculated at 1-ns interval. (H) Native-PAGE and immunoblot analysis of lysates from HEK-293T cells expressing FLAG-tagged wild-type Orf6 or the α1-facet mutant (F7A/T10A/I14A/I17A/I18A). (I) Immunoblot analysis of wild-type Orf6 and the α1-facet mutant across sucrose gradient fractions. Cell lysates were separated on a 5–30% linear sucrose gradient by ultracentrifugation (33,000 r.p.m., 18 h) and fractionated from bottom to top. Fractions 1–14 were analyzed by Western blot. (J) Quantification of the protein distribution across the gradient. The relative intensity of each fraction was normalized to the total protein signal of all fractions. Data are representative of two independent experiments.

We next tested the stability of these models using 1-μs all-atom MD simulations of linear and helical assemblies, with a free tetramer as a control (*SI Appendix*, Fig. S3*E*). Both higher-order assemblies remained stable and showed lower structural deviation and flexibility than the free tetramer (*SI Appendix*, Fig. S3 *F* and *G*). Contact analysis further confirmed that inter-tetramer interactions between hydrophobic patches on adjacent α1 facets were persistent and stable across both assembly modes, maintaining a minimum interface distance of ∼2.1 Å and an interfacial area of ∼2,300 Å² (Fig. 4 *B* to *G* and *SI Appendix*, Fig. S3*H*). Notably, T10 was also frequently involved in the inter-tetramer contact network through its β-methyl group (Fig. 4 *B* and *C*). This observation may help explain why substitution of T10 with alanine alters the assembly landscape and improves the homogeneity of MBP-Orf6 (Fig. 2*A*).

Finally, we biochemically validated the importance of the α1-facet by constructing the α1-facet mutant (F7A/T10A/I14A/I17A/I18A), while I11 was excluded because of its requirement for protein expression. In HEK-293T cells, this mutant demonstrated a pronounced shift toward lower-molecular-weight species on Native-PAGE compared to wild-type Orf6 (Fig. 4*H*). Furthermore, sucrose gradient sedimentation confirmed this disruption, as the α1-facet mutant was significantly enriched in the lighter fractions (Fig. 4 *I* and *J*). These results establish the hydrophobic α1-facet as the critical driver for higher-order Orf6 assembly and provide a molecular basis for the structural heterogeneity of the protein in the cellular environment.

### Orf6 self-assembly is required for full antagonism of IFN signaling

To determine whether Orf6 assembly contributes to immune antagonism, we assessed the capacity of Orf6 variants spanning different oligomeric states to inhibit IFN-I signaling (Fig. 5*A*). Initial validation via co-immunoprecipitation (Co-IP) confirmed that neither the α1-facet mutations nor the N-terminal truncations impaired binding to the Rae1–Nup98 complex (*SI Appendix*, Fig. S4*A*), ensuring that their functional effects were not caused by loss of host-factor association.

**Figure 5.**
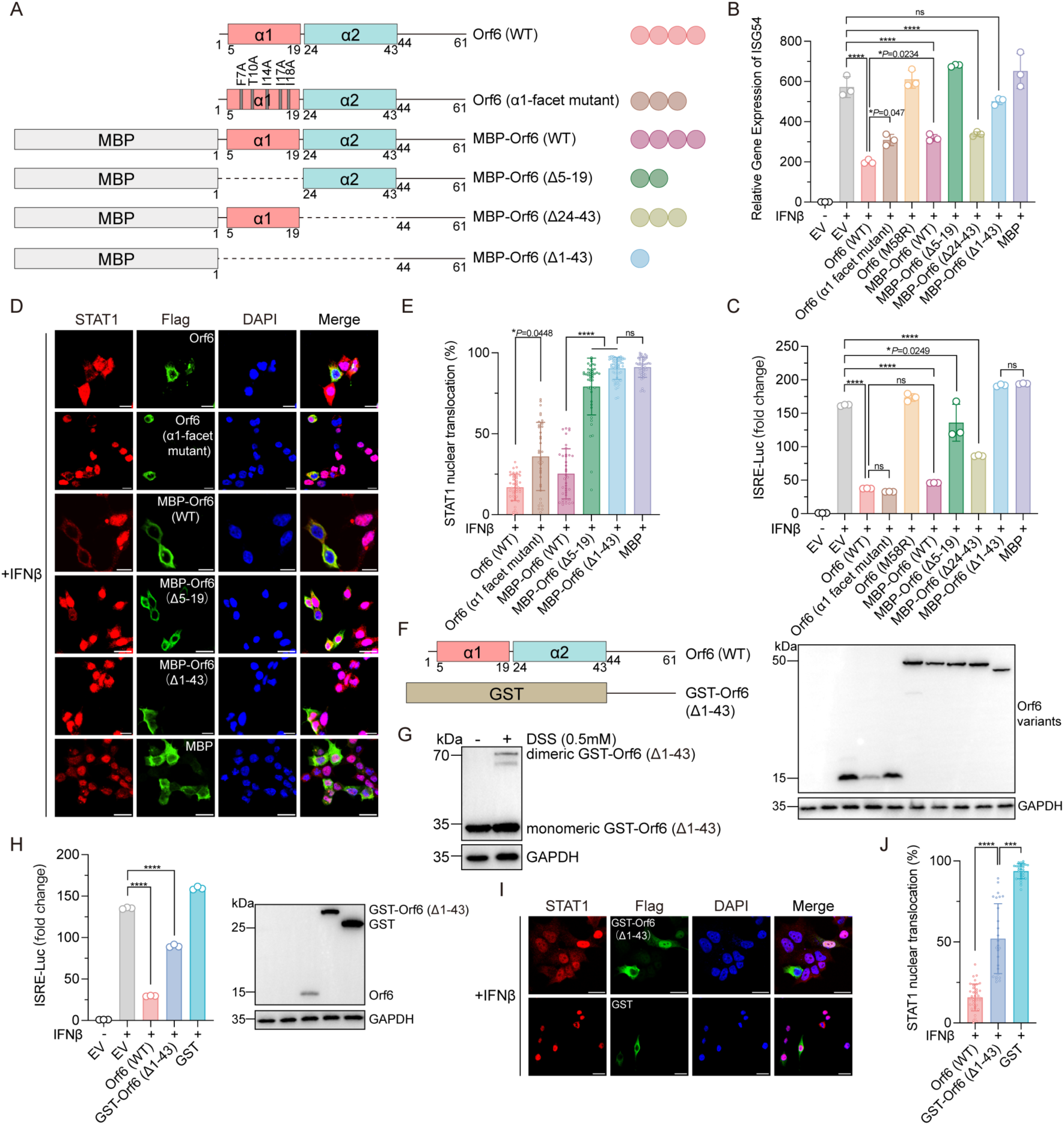
Orf6 oligomerization is required for full suppression of IFN-I signaling. (A) Schematic representation of Orf6 variants with different oligomerization states. Circle number qualitatively indicates the relative degree of higher-order assembly, from monomeric to extensive oligomerization. (B and C) Effects of wild-type Orf6 and the indicated variants on IFN-β-induced ISG54 expression (B) and ISRE-promoter activation (C). HEK-293T cells expressing the indicated Orf6 variants or empty vector (EV) were treated 24 h after transfection with 1,000 U/mL IFN-β for 18 h (B) or 12 h (C). ISG54 expression was measured by RT–qPCR, and ISRE activity was measured using ISRE-luc and TK-Renilla reporters. Protein expression in (C) was confirmed by Western blotting. Data are representative of three independent experiments and shown as the mean ± SD. (\**P* < 0.05, \*\*\*\**P* < 0.0001; one-way ANOVA with Tukey’s multiple comparisons test, n = 3). (D and E) Effects of Orf6 and its variants on IFN-β-induced STAT1 nuclear translocation. Cells expressing the indicated constructs or EV were treated with 1,000 IU/mL IFN-β for 2 h and analyzed by confocal microscopy (D). STAT1 nuclear translocation was quantified in (E) (n = 50 cells per condition). \**P* < 0.05, \*\*\*\**P* < 0.0001; Kruskal–Wallis test with Dunn’s multiple-comparisons test. Scale bars, 10 μm. (F) Schematic representation of wild-type Orf6 and GST-Orf6(Δ1–43). (G) In-cell crosslinking analysis of GST-Orf6(Δ1–43). HEK-293T cells expressing FLAG-tagged GST-Orf6(Δ1–43) were treated with 0.5 mM DSS and analyzed by immunoblotting. (H) ISRE-promoter assay performed as in (C) using wild-type Orf6, GST-Orf6(Δ1–43), or EV. Protein expression was assessed by Western blotting. (I and J) STAT1 nuclear translocation assay performed as in (D and E) using GST-Orf6(Δ1–43) or GST alone. Representative confocal images are shown in (I), and quantification is shown in (J) (n = 50 cells per condition). \*\*\**P* < 0.001, \*\*\*\**P* < 0.0001; Kruskal–Wallis test with Dunn’s multiple-comparisons test. Scale bars, 10 μm. Wild-type Orf6 data are reproduced from (E).

We first measured IFN-β-stimulated ISG54 gene expression. While WT Orf6 and its MBP-fusion counterpart robustly suppressed ISG54 expression, assembly-deficient mutants exhibited varying degrees of functional attenuation (Fig. 5*B*). The α1-facet mutant caused a moderate but statistically significant reduction in inhibitory potency. MBP-Orf6 (Δ5–19) was more strongly impaired than MBP-Orf6 (Δ24–43), reinforcing the greater contribution of α1 to assembly.

Crucially, the completely monomeric MBP-Orf6 (Δ1–43) mutant almost entirely lost its inhibitory effect (Fig. 5*B*). ISRE-luciferase assays gave similar results: disruption of assembly progressively reduced suppression of IFN-β-induced reporter activation, and MBP-Orf6 (Δ1–43) was comparable to the empty-vector control (Fig. 5*C*).

We next visualized STAT1 subcellular distribution by confocal microscopy. In control cells, IFN-β stimulation promoted efficient STAT1 nuclear translocation, which was potently blocked by the overexpression of WT Orf6 or MBP-Orf6 (Fig. 5*D*). However, this nuclear blockade was partially or completely rescued in cells expressing oligomerization-deficient variants (Fig. 5*D*).

Quantification of the nuclear-to-total STAT1 fluorescence ratio confirmed a graded loss of inhibition with increasing disruption of Orf6 assembly (Fig. 5*E*). Specifically, the monomeric Δ1–43 truncation showed a nuclear translocation index nearly identical to the MBP-only control, whereas the α1-facet mutant retained partial inhibitory capacity (Fig. 5*E*). Collectively, these results demonstrate that Orf6 assembly is required for full suppression of IFN signaling and STAT1 nuclear translocation.

To further verify whether this functional impairment was a direct consequence of the loss of physical assembly rather than simply deletion of N-terminal residues, we replaced the N-terminal domain of Orf6 with the constitutively dimeric GST tag (Fig. 5 *F* and *G*). GST-Orf6 (Δ1–43) retained binding to the Rae1–Nup98 complex (*SI Appendix*, Fig. S4*B*) and partially restored inhibition of ISRE activation and STAT1 nuclear translocation compared with the monomeric Δ1–43 mutant (Fig. 5 *H* to *J*). Thus, restoring oligomerization can partially rescue Orf6 activity even in the absence of its native N-terminal assembly domain, supporting a direct role for self-assembly in enhancing immune antagonism.

### Orf6 N-terminal truncation recombinant viruses replicated to lower level in the nasal turbinates of infected hamsters

To assess the contribution of Orf6 N-terminal assembly during authentic SARS-CoV-2 infection, we generated recombinant reporter viruses expressing either full-length Orf6 or the N-terminally truncations (rOrf6Δ5–19 and rOrf6Δ1–43). An mNeonGreen (mNG) reporter was placed upstream of Orf6 and separated by a T2A self-cleaving peptide, allowing all Orf6 variants to be expressed from the same reporter cassette (Fig. 6*A*) (24, 25). All recombinant viruses were successfully rescued in VeroE6-TMPRSS2 cells and induced observable cytopathic effects (CPE) alongside robust green fluorescence signals (Fig. 6*B*). Furthermore, next-generation sequencing verified that all rescued viruses possessed the correct sequences with no unexpected mutations. Examination of plaque morphology revealed that the three mNG-tagged viruses formed clear and comparable plaques on VeroE6 monolayers, although their plaques were smaller than those of the parental rSARS-CoV-2 virus (Fig. 6*C*).

**Figure 6.**
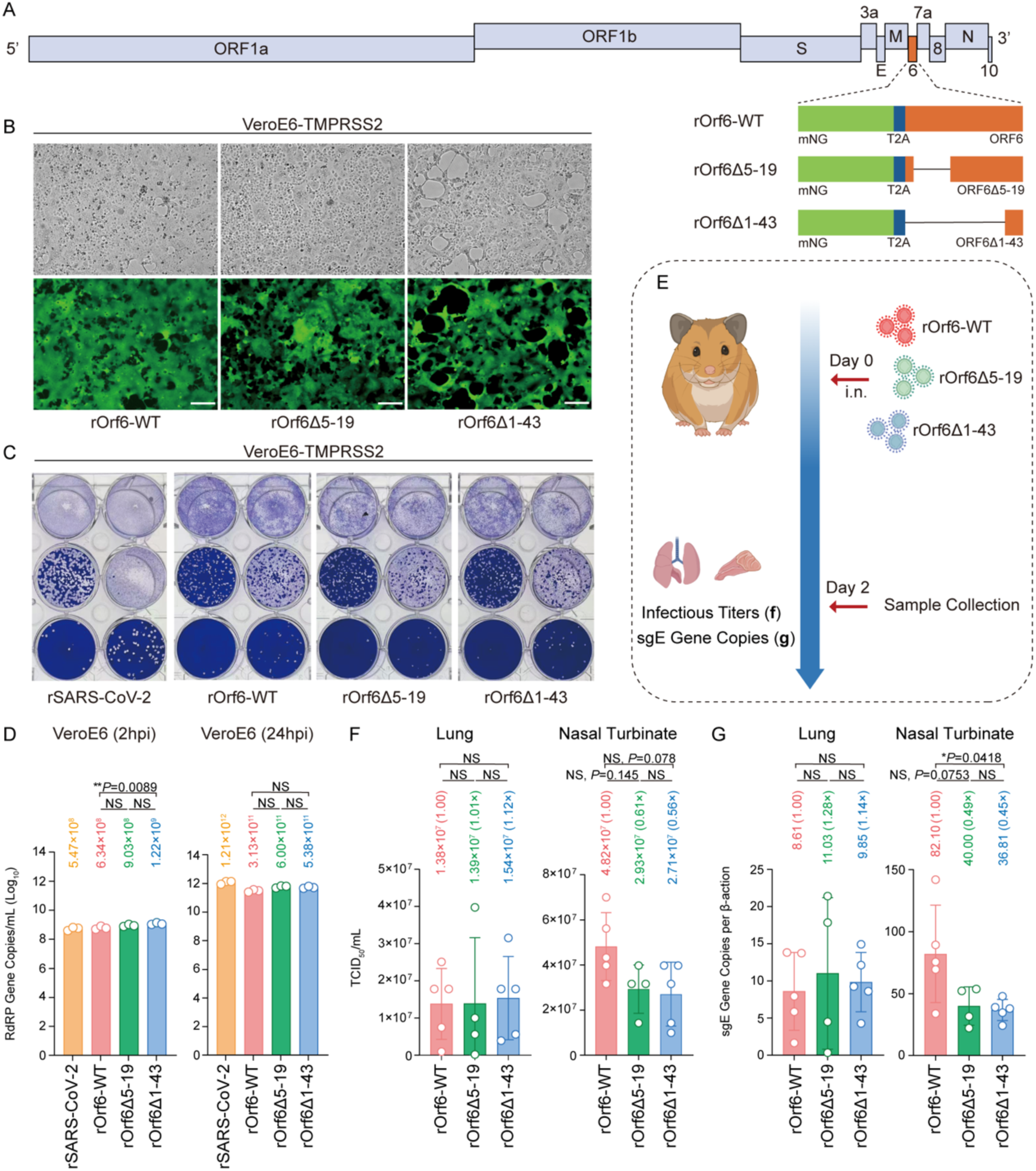
Replication of recombinant SARS-CoV-2 carrying Orf6 N-terminal truncations *in vitro* and *in vivo*. (A) Schematic representation of the recombinant SARS-CoV-2 viral genome constructs. Recombinant viruses expressing full-length wild-type Orf6 (rOrf6-WT), rOrf6Δ5–19 and rOrf6Δ1–43 were generated. An mNeonGreen (mNG) reporter gene and a T2A self-cleaving peptide sequence were inserted upstream of the Orf6 sequence. (B) Cytopathic effects and green fluorescence signals in VeroE6-TMPRSS2 cells infected with rOrf6-WT, rOrf6Δ5–19, or rOrf6Δ1–43 viruses. Images were captured at 48 hours post-infection (hpi). Scale bar, 200 μm. (C) Plaque morphology of parental rSARS-CoV-2, rOrf6-WT, rOrf6Δ5–19 and rOrf6Δ1–43 viruses on VeroE6-TMPRSS2 cell monolayers under crystal violet staining. (D) Viral replication kinetics *in vitro*. VeroE6 cells were infected with the indicated viruses (MOI = 0.5), and intracellular viral load was quantified via RT-qPCR targeting the SARS-CoV-2 RdRP gene copies at 2 hpi and 24 hpi. (E) Schematic of the hamster infection experiment. Golden hamsters were intranasally (i.n.) inoculated with 1×10^5^ PFU of rOrf6-WT, rOrf6Δ5–19, or rOrf6Δ1–43 on Day 0, (n = 5, 4, 5). This figure was created by BioRender. (F and G) Viral load of rOrf6-WT, rOrf6Δ5–19, or rOrf6Δ1–43 in hamster lungs and nasal turbinates. Hamster lungs and nasal turbinates were harvested for detection of infectious titers (F) or sgE gene copies (G) (n = 5, 4, 5). Data are shown as the mean ± SD (\**P* < 0.05; one-way ANOVA with Tukey’s multiple comparisons test).

To further evaluate *in vitro* replication kinetics, we quantified intracellular viral RNA copies targeting the SARS-CoV-2 RdRP gene in infected VeroE6 cells. By 24 h post-infection (hpi), while rOrf6-WT, rOrf6Δ5–19 and rOrf6Δ1–43 exhibited a slight decrease in viral copies compared to the parental rSARS-CoV-2 strain, no statistically significant differences in replication levels were observed between the three recombinant viruses (Fig. 6*D*). These results suggest that truncation of the Orf6 N-terminus does not fundamentally impair SARS-CoV-2 replication efficiency or plaque formation capacity in VeroE6 cells.

We next evaluated the impact of Orf6 truncations on viral replication *in vivo* using the Syrian hamster infection model (Fig. 6*E*) (26, 27). Hamsters were intranasally inoculated with 1×10^5^ PFU of rOrf6-WT, rOrf6Δ5–19, or rOrf6Δ1–43, and tissues were harvested at 2 days post-infection (dpi) to assess infectious viral titers and subgenomic RNA (sgRNA) loads. Quantification of infectious viral titers in respiratory tissues revealed no statistically significant difference in the lungs among the three viral groups (Fig. 6*F*, left panel). In the nasal turbinates, however, both the rOrf6Δ5–19 and rOrf6Δ1–43 exhibited a noticeable attenuation in infectious titers compared to the rOrf6-WT group (0.61- and 0.56-fold, respectively), though the difference did not reach statistical significance (*P* = 0.145 and *P* = 0.078 for rOrf6Δ5–19 and rOrf6Δ1–43, respectively) (Fig. 6*F*, right panel). Consistently, quantification of SARS-CoV-2 subgenomic E (sgE) gene copies demonstrated that viral RNA loads in the lung remained comparable across all infected groups (Fig. 6*G*, left panel). In contrast, hamsters infected with the truncated variants exhibited reduced sgE RNA levels in the nasal turbinates compared to those infected with rOrf6-WT (*P* = 0.0753 and *P* = 0.0418, for rOrf6Δ5–19 and rOrf6Δ1–43, respectively) (Fig. 6*G*, right panel).

Taken together, these results indicate that the Orf6 N-terminal region contributes to viral fitness in the upper respiratory tract *in vivo*, while having little detectable effect on lung viral burden at the early time point.

## Discussion

Severe COVID-19 is closely associated with dysregulated innate immunity, including delayed type I IFN signaling and subsequent hyperinflammation. SARS-CoV-2 Orf6 is a potent viral IFN antagonist and has been reported to inhibit both host mRNA export and the nuclear import of transcription factors such as STAT1 and IRF3. Although the CTT of Orf6 has been shown to engage the Rae1–Nup98 complex at the NPC, how the full-length protein is organized to achieve potent inhibition of host nuclear transport has remained unclear.

In this study, we identify the Orf6 N terminus as an assembly module rather than solely a membrane-associated segment. Cytosolic Orf6 formed detergent-sensitive HMW oligomers (Fig. 1), and the crystal structure of MBP-Orf6(T10A) captured a tetrameric N-terminal core stabilized by hydrophobic interfaces (Fig. 2 and 3). Molecular docking, MD simulations, negative-stain EM and α1-facet mutagenesis further support a model in which exposed hydrophobic α1-facets promote higher-order Orf6 assembly (Fig. 4 and *SI Appendix*, Fig. S2). Thus, our work provides a high-resolution framework for understanding the intrinsic assembly propensity of the Orf6 N-terminal region.

Our functional data indicate that this assembly is required for full Orf6 antagonistic potency. Disruption of N-terminal assembly weakens Orf6-mediated suppression of IFN-induced ISG expression, ISRE reporter activation, and STAT1 nuclear translocation, even though Rae1–Nup98 binding was preserved (Fig. 5). Conversely, replacing the N-terminal assembly region with a heterologous GST dimerization module partially restored inhibitory activity (Fig. 5). These findings support a model in which N-terminal self-assembly organizes multiple C-terminal Rae1–Nup98-binding motifs and may increase their effective valency at the NPC, thereby enhancing inhibition of IFN-induced nuclear transport.

Using reverse genetics, we showed that recombinant SARS-CoV-2 viruses carrying N-terminal Orf6 deletions could be rescued and remained replication-competent in VeroE6 cells under the tested conditions, consistent with previous reports showing that Orf6 deletion does not necessarily cause a major defect in basal *in vitro* viral growth kinetics (10, 28, 29). Interestingly, in hamsters the truncation viruses showed a tissue-specific phenotype. Viral burden in the lungs was comparable among rOrf6-WT, rOrf6Δ5–19 and rOrf6Δ1–43 at 2 dpi, whereas both truncation viruses showed lower infectious titers and sgE RNA levels in the nasal turbinates, with the reduction in sgE reaching statistical significance for rOrf6Δ1–43 (Fig. 6). Given that the virus replication efficiency in the upper respiratory tract is a critical determinant of viral shedding(30–32), these findings imply a potential role for Orf6 in modulating SARS-CoV-2 transmissibility.

The biophysical mechanism by which Orf6 assembly enhances nuclear transport inhibition remains to be defined. One possibility is that self-assembly increases the effective avidity or residence time of Orf6 at the NPC by organizing multiple Rae1–Nup98-binding C-terminal tails. The partial rescue achieved by GST-mediated dimerization is consistent with this model, although multivalent engagement has not been directly measured and does not necessarily imply increased bulk Rae1–Nup98 association. Orf6 has also been reported to associate with several host factors involved in IFN signaling or nucleocytoplasmic transport, including RIG-I, MAVS, STAT1/2 and the importin subunits KPNA1/2 (4, 6, 33, 34). If some of these interactions are weak, transient, or indirect, higher-order Orf6 assembly could amplify their functional consequences through multivalent engagement. Direct measurement of such retention events will be required to evaluate this possibility.

A second, non-mutually exclusive possibility is that higher-order Orf6 engagement perturbs the local organization or dynamics of the NPC permeability barrier. Nup98 and other FG-nucleoporins form a selective and dynamic transport environment through transient multivalent interactions (35, 36). By engaging Rae1–Nup98 through multiple CTTs, Orf6 assemblies may alter the accessibility or dynamics of this interface and thereby increase the barrier for selected transport cargoes. At present, this remains a mechanistic hypothesis rather than a direct conclusion from our data. Live-cell transport assays, super-resolution imaging, and reconstituted NPC or FG-repeat systems will be useful for determining whether Orf6 assemblies physically remodel transport-barrier behavior.

Several limitations should be noted. First, although our crystal structure was obtained from a full-length Orf6 construct, the flexible C-terminal region was not resolved. Therefore, our high-resolution structure defines the N-terminal assembly core rather than the complete architecture of full-length Orf6. Second, the higher-order assembly models are inferred from docking, MD simulations, biochemical disruption and negative-stain EM, but high-resolution structures of native Orf6 assemblies remain unavailable. Third, the MBP fusion and the T10A homogenizing mutation were necessary for structural determination, but may influence the assembly landscape. We therefore interpret the tetramer as a stable assembly module rather than the only possible physiological state of Orf6. Finally, although our functional data establish that N-terminal assembly is required for full Orf6 IFN antagonistic activity, the precise spatial relationship between Orf6 assemblies, Rae1–Nup98, and transport cargoes at the NPC remains to be defined.

In summary, our study reveals that SARS-CoV-2 Orf6 uses its N-terminal helices to form an organized assembly core that supports higher-order self-association and enhances its blockade of host nuclear transport. This mechanism expands the prevailing C-terminal Rae1–Nup98-binding model by identifying self-assembly as an additional layer of Orf6 immune antagonism. By defining the interfaces that stabilize Orf6 oligomerization, our work provides a structural framework for understanding how this small viral protein achieves potent immune suppression and for exploring whether its assembly interfaces can be therapeutically targeted.

## Materials and Methods

### Reagents

Antibody against FLAG was purchased from MCE (Cat#: HY-P80111). Antibody against Rae1 was purchased from abcam (Cat#: ab124783). Antibodies against Nup98 (Cat#: 2598T) and STAT1 (Cat#: 14994T) were purchased from Cell Signaling technology. Antibodies against GAPDH (Cat#: AC002) and β-actin (Cat#: AC004) were purchased from Abclonal. HRP-conjugated goat anti-mouse (Cat#: AS003) or rabbit (Cat#: AS014) IgG were purchased from Abclonal. Anti-FLAG affinity resin was purchased from GenScript (Cat#: L00432). Alexa Fluor 647-conjugated goat anti-mouse IgG (H+L) (Cat#: AS059) and Alexa Fluor 488-conjugated goat anti-rabbit IgG (H+L) (Cat#: AS053) were purchased from Abclonal. IFN-β was purchased from prospec (Cat#: CYT-234). Disuccinimidyl suberate (DSS) was purchased from ThermoFisher Scientific (Cat#: A39267).

### Plasmids

The gene encoding full-length SARS-CoV-2 Orf6 was synthesized and codon optimized for expression in *E. coli*, then cloned into pMAT9s vector containing an uncleavable N-terminal MBP fusion tag (37). Five mutations in the MBP tag (D83A, K84A, E173A, N174A, K240A) were introduced to facilitate crystallization (38). All point and truncation mutations were generated by PCR-based mutagenesis. The mammalian expression vectors pcDNA3.1 encoding SARS-CoV or SARS-CoV-2 Orf6 fused to a FLAG tag at the C terminus were kindly provided by Huabin Tian from Chinese Academy of Sciences. In addition, full-length cDNAs encoding human Rae1, Nup98 and STAT1 were PCR amplified from the human cDNA and cloned into pcDNA3.1 vector.

### Cells

HEK-293T cells were cultured in DMEM supplemented with 10% fetal bovine serum and 1% penicillin–streptomycin.

### Protein expression and purification

The recombinant full-length SARS-CoV-2 Orf6 and the T10A mutant were expressed in *E. coli* BL21/pGro7 (Stratagene). The transformed cells were grown at 37°C in Terrific Broth until the OD reached ∼0.2 and chaperone protein expression was induced with 0.5 mg/mL l-arabinose. At an OD of ∼1.0, Orf6 expression was induced using 0.3 mM IPTG at 18°C for 20 h. Cells were pelleted and resuspended in a buffer containing 50 mM Tris-HCl (pH 8.0), 300 mM NaCl, 5% glycerol, and 1 mM phenylmethylsulfonyl fluoride (PMSF), and then lysed using a high-pressure cell disrupter (JNBIO). The lysate was centrifuged for 60 min at 18000 × g at 10°C, followed by purification using a MBPTrap HP affinity column (GE Healthcare). Orf6 and the T10A mutant were eluted with elution buffer containing 50 mM Tris-HCl (pH 8.0), 200 mM NaCl and 10 mM maltose. All proteins were pooled and applied to a HiTrap Q HP column (GE Healthcare) and separated using a 50–300 mM NaCl gradient in 50 mM Tris-HCl (pH 8.0). Orf6 and the T10A mutant were further purified through size-exclusion chromatography using a Superose 6 increase 10/300 GL column (GE Healthcare) equilibrated with a buffer containing 20 mM Tris-HCl (pH 8.0), 150 mM NaCl and 2 mM maltose.

### Crystallization and structure determination

To crystallize MBP-Orf6 (T10A), the purified protein was concentrated to approximately 60 mg/mL and buffer-exchanged into a solution containing 10 mM Tris-HCl (pH 8.0) and 2 mM maltose using an ultrafiltration centrifugal concentrator (Millipore). Protein crystallization screening was carried out in 96-well sitting-drop vapor diffusion plates in MRC 2 Lens format (SWISSCI) at 20°C. The T10A mutant of SARS-CoV-2 Orf6 was crystallized using 1 μL of the protein (60 mg/mL) and 1 μL of a reservoir solution consisting of 12% PEG 8000, 100 mM sodium cacodylate pH 5.5, 100 mM calcium acetate. Crystals were formed and grew to maximum size in about one week and subsequently cryoprotected in the reservoir solution with the addition of 20% glycerol and flash frozen in liquid nitrogen.

Diffraction data were collected at the Shanghai Synchrotron Radiation Facility (SSRF) beamline BL02U1. Diffraction data were indexed and integrated with XDS (39) and scaled with AIMLESS (40) through the autoPROC pipeline (41). Because the diffraction data were anisotropic, anisotropy correction was performed with STARANISO (42) as implemented in autoPROC, and the anisotropy-corrected dataset was used for subsequent structure solution, model building, and refinement. The structure of SARS-CoV-2 Orf6 T10A mutant was solved by molecular replacement (43) with PHASER (44) using the coordinates of MBP (PDB ID: 5WQ6) as the search model. The model of SARS-CoV-2 Orf6 T10A mutant was built using Coot (45) and refined using Phenix (46). Details of the data collection and refinement statistics are summarized in *SI Appendix*, Table S1. All structural figures were generated with PyMOL (Version 2.3.0 Schrödinger, LLC).

### Negative-stain electron microscopy

To prepare the negative-stain EM samples of MBP-Orf6, the purified protein was diluted to approximately 0.02 mg/mL in buffer with 20 mM Tris-HCl (pH 8.0), 150 mM NaCl and 2 mM glucose. A 3-μL aliquot of MBP-Orf6 (T10A) was applied to carbon-coated 200-mesh Cu/Rh Maxtaform grids (Zhong Jing Ke Yi, Beijing), which were plasma cleaned for 30 s using the PELCO glow discharge cleaning system (Ted Pella) with atmospheric gasses at 20 mA. The samples were stained using 2% (w/v) uranyl acetate solution, then blotted and air-dried. Micrographs were recorded on a Thermo Scientific Talos L120C transmission electron microscope operated at 120 kV, a nominal magnification of 57,000×, and a 2.47 Å pixel size. Particles were picked and subjected to reference-free 2D classification using CryoSPARC software (47) v2.15.0.

### Native-PAGE and Immunoblotting

HEK-293T cells were harvested 48 h post-transfection and lysed in a hypotonic buffer (25 mM Tris-HCl, pH 7.5) supplemented with protease inhibitors. For detergent-treated samples, DDM was added at the indicated concentrations, followed by incubation on ice for 30 min. The cells were then mechanically disrupted using a pre-cooled micro-pestle. To restore physiological ionic strength, the NaCl concentration was adjusted to 150 mM prior to centrifugation at 15,870×g for 15 min at 4 °C. For samples containing DDM, Coomassie Brilliant Blue G-250 was added to the mixture to facilitate protein migration. Electrophoresis was performed using a running buffer composed of 25 mM Tris and 250 mM Glycine. Following separation, proteins were transferred onto PVDF membranes. To remove residual G-250 dye, membranes were washed in 100% methanol for 10 min on a shaker, followed by a 5-min rinse in TBST. The membranes were then blocked and incubated with primary antibodies as previously described. All Western blot images were scanned and collected using Tanon 4600SF.

### Molecular Dynamics Simulations

The initial atomic coordinates of Orf6 trimer-of-tetramers were derived from a hybrid docking of three Orf6 tetramers using the Hdock server (48). The crystal structure of MBP-Orf6 (T10A) was used as the starting template. The alanine at position 10 was mutated back to the native Threonine using the PyMOL mutagenesis wizard to restore the wild-type sequence for all computational analyses. Before MD simulation, the C-terminal regions of Orf6 trimer-of-tetramers were built using MODELLER v10.6 (49). All MD simulations with periodic boundary conditions were carried out using the GROMACS software package (version 2019.6) with the CHARMM36-jul2022 protein force field and TIP3P water model. The short-range electrostatic and van der Waals interactions were both cut off at 10 Å. All bond lengths were constrained by the P-LINCS algorithm.

The proteins were solvated in a triclinic box, maintaining a 1.0 nm distance between the protein and the box boundary, and neutralized with 0.15 M Na^+^ and Cl^−^ ions. Energy minimization was performed for 50,000 steps using the steepest descent algorithm with a maximum force of <100 kJ/mol/nm. Then, a 100-ps NVT equilibration at 300 K was performed, employing the V-rescale thermostat for temperature coupling. Subsequently, a 200-ps NPT equilibration was conducted to maintain a pressure of 1 atm using the Parrinello-Rahman barostat. The production MD simulations were then performed for 1 μs with a timestep of 2 fs under NPT conditions without positional restraints. All simulations were carried out at constant temperature (300 K) and pressure (1 atm). The resulting structures and trajectories were visualized and analyzed using PyMOL.

### Co-IP and Western blotting

HEK-293T cells in 6-cm dishes were transfected with the indicated plasmids and lysed in 600 μL of lysis buffer [50 mM Tris-HCl, pH 8.0; 150 mM NaCl; 1% Triton X-100; 1 mM phenylmethanesulfonyl fluoride; and EDTA-free protease inhibitor cocktail (Roche 04693)] for 60 min at 4 °C. Cell lysates were clarified by centrifugation at 15,870 × g for 15 min at 4 °C. A 50-μL aliquot of each lysate was retained as input, and the remainder was incubated with anti-FLAG-M2-conjugated agarose for 5 h at 4 °C. The beads were washed five times with lysis buffer and boiled in SDS-PAGE loading buffer. Samples were analyzed by SDS-PAGE and immunoblotting with the indicated antibodies.

### Sucrose gradient sedimentation

HEK-293T cells expressing the indicated proteins were harvested 24 h post-transfection and washed twice with ice-cold PBS. The cell pellet was resuspended in a lysis buffer (25 mM Tris-HCl pH 7.5, 150 mM NaCl, 0.05% (vol/vol) DDM, and protease inhibitor cocktail). Mechanical lysis was performed on ice using a pre-chilled Dounce homogenizer with 20–30 strokes (tight pestle). The resulting lysate was clarified by centrifugation at 15,870×g for 15 min at 4 °C to remove nuclei and unbroken cells. A 4-mL continuous 5%–30% (wt/wt) sucrose gradient was prepared in TBS buffer (25 mM Tris-HCl, 150 mM NaCl, pH 7.5) by layering decreasing concentrations of sucrose and allowing horizontal diffusion at 4 °C for 1 h. The clarified supernatant (approximately 400 μL) was gently loaded onto the top of the gradient. Centrifugation was performed using a Beckman SW 55 Ti rotor at 33,000 r.p.m. for 18 h at 4 °C with slow acceleration and deceleration. Then the gradient was manually fractionated from the bottom by puncturing the tube with a needle. A total of 20 fractions (0.2 mL each) were collected. The distribution of the target proteins across the fractions was analyzed by SDS-PAGE and immunoblotting using the indicated antibodies. For quantitative analysis, the protein signal intensity of each fraction was measured using ImageJ and normalized to the total intensity across all fractions.

### Quantitative real-time PCR analysis

Total RNA was extracted by using TRIeasy® Total RNA Extraction Reagent (Yeasen, Cat#: 10606ES60) and reverse-transcribed into cDNA using Hifair® III 1st Strand cDNA Synthesis SuperMix (Yeasen, Cat#:11141ES60). cDNAs were prepared for the real-time PCR by using Hieff UNICON® Universal Blue qPCR SYBR Green Master Mix (Yeasen, Cat#: 11184ES08). GAPDH-specific primers were 5’ CAATGACCCCTTCATTGACC 3’ and 5’ TTGATTTTGGAGGGATCTCG 3’ while ISG54 primers were 5’ CTGCAACCATGAGTGAGAA 3’ and 5’CCTTTGAGGTGCTTTAGATAG 3’, respectively.

### Luciferase reporter assay

HEK-293T cells were cultured in 12-well plates and transfected with an empty vector plasmid, plasmids expressing indicated proteins and luciferase reporter plasmids. After 24 h transfection, cells were treated with IFN-β (1000 IU/mL) for 12 h and then lysed. The cell lysates were used to determine luciferase activity using a Dual Luciferase Reporter Assay System (Promega, Cat#: E1910) according to the manufacturer’s instructions. A Tecan plate reader was used to quantify Firefly and Renilla luciferase signals.

### Immunofluorescence assay (IFA)

HEK-293T cells were seeded into 6-well glass bottom plates (Solarbio, Cat#: YA0352) the day before transfection. After a 24 h transfection with an empty vector and indicated plasmids, cells were either mock treated or treated with IFN-β (1000 IU/ mL) for 2 h. Cells were fixed with immunol staining fix solution (Beyotime, Cat#: P0098) for 10 min and washed three times with DPBS (Gibco, Cat#: 14190144), followed by permeabilized with Saponin (Beyotime, Cat#: P0095) for 10 min. Cells were blocked with 3% BSA in PBST for 1 h and incubated with indicated primary antibodies in 3% BSA overnight at 4°C and then with fluorophore-conjugated secondary antibodies for 1 h at room temperature. Finally, samples were mounted on microscope slides (Beyotime, Cat#: FSL005) and stained with DAPI (abcam, Cat#: ab104139). Fluorescence images were obtained with a laser scanning confocal microscope (LSM980, Zeiss, Germany) and analyzed with Fiji software v2.14.0 (ImageJ).

### Viruses and Biosafety Statement

All recombinant SARS-CoV-2 variants were propagated and titrated via plaque assays in VeroE6-TMPRSS2 cells. All *in vitro* and *in vivo* experimental procedures involving infectious viruses were strictly conducted in accordance with the approved standard operating protocols within the Biosafety Level 3 (BSL-3) facility at the Department of Microbiology, The University of Hong Kong (HKU).

### Construction of Recombinant SARS-CoV-2 BAC Plasmids

The full-length complementary DNA (cDNA) of ancestral SARS-CoV-2 (strain HKU-001a) assembled into the pSMART-BAC vector via DNA assembly (Cat# E2621S, New England Biolabs, USA) was utilized as the parental backbone. To generate the full-length control plasmid (mNG-T2A-Orf6-WT), the mNeonGreen (mNG) fluorescent protein gene was inserted immediately upstream of the Orf6 coding region, separated by a self-cleaving T2A peptide sequence. Based on this parental construct, two Orf6 truncation mutant plasmids were engineered via DNA assembly: mNG-T2A-Orf6Δ1–43, which lacked the entire Orf6 N-terminal domain (amino acids 1–43), and mNG-T2A-Orf6Δ5–19, which lacked the α1-helix (amino acids 5–19). In both mutant constructs, the truncated Orf6 sequences were arranged downstream of the mNG-T2A cassette. All engineered mutations and insertions were verified by NGS. The correct recombinant BAC clones were transformed into BAC-Optimized Replicator v2.0 Electrocompetent Cells (Cat# 60210-1, LGC Biosearch Technologies, UK). Ultrapure, high-quality full-length BAC plasmid DNA was subsequently extracted for viral rescue.

### Rescue and Characterization of Recombinant Viruses

To rescue the recombinant infectious viruses rOrf6-WT, rOrf6Δ1–43, and rOrf6Δ5–19, VeroE6-TMPRSS2 cells were transfected with 2.5 μg of the respective full-length BAC plasmid DNA using Lipofectamine 3000 Transfection Reagent (Cat# L3000015, Thermo Fisher Scientific, USA). At 48 hours post-transfection, the culture supernatants were harvested and inoculated onto fresh VeroE6-TMPRSS2 cells for viral passage. The sequence integrity of the rescued recombinant virus stocks and the absence of unintended mutations across the entire viral genome were rigorously validated via whole-genome NGS.

### RNA extraction and one-step reverse transcription-quantitative polymerase chain reaction (RT-qPCR)

For *in vitro* samples, viral RNA was extracted from infected cells using the QIAsymphony RNA Kit (Cat# 931636, Qiagen, Germany). For *in vivo* samples, viral RNA from hamster lungs and nasal turbinates was isolated with the RNeasy Mini Kit (Cat# 74106, Qiagen). Subsequently, RT-qPCR was carried out utilizing the QuantiNova Probe RT-PCR Kit (Cat# 208354, Qiagen) or the QuantiNova SYBR Green RT-PCR Kit (Cat# 208154, Qiagen) on the LightCycler 480 Real-Time PCR System (Roche, Switzerland) as we previously described (50).

### Cell Culture and *In Vitro* Viral Infection

VeroE6 cells were obtained from the American Type Culture Collection (ATCC). VeroE6-TMPRSS2 cells were acquired from the Japanese Collection of Research Bioresources (JCRB) Cell Bank. To maintain selection pressure, the culture medium for VeroE6-TMPRSS2 cells was supplemented with 1 mg/mL G418 (Cat# ant-gn-5, InvivoGen, USA) and cultured at 37°C in a humidified incubator with 5% CO_2_ and were routinely verified to be mycoplasma-free. For *in vitro* replication kinetics evaluation, cells were seeded into 96-well plates and subsequently infected with recombinant SARS-CoV-2 variants at a multiplicity of infection (MOI) of 0.1 or 0.5.

### Virus infection in Syrian golden hamsters

All animal experiments were approved by the Committee on the Use of Live Animals in Teaching and Research (CULATR) at The University of Hong Kong (HKU). Male Syrian golden hamsters (4–6 weeks old) were obtained from the Centre for Comparative Medicine Research (CCMR) at HKU and maintained in individually ventilated cages under controlled environmental conditions (21–23 °C, 65% humidity, and a 12 h/12 h light/dark cycle) (51). For infection, hamsters were randomly assigned to experimental groups and anesthetized via intraperitoneal injection of a ketamine and xylazine mixture. Animals were then intranasally inoculated with 10^5^ PFU of rOrf6-WT, rOrf6Δ5–19, or rOrf6Δ1–43 virus in a 50 µL volume of DMEM. At 2 days post-infection (dpi), the animals were euthanized, and tissues were harvested for virological analyses.

## Acknowledgments

We thank Suwen Zhao (ShanghaiTech University, Shanghai, China.) for valuable discussion related to molecular dynamics. We also thank the staff at beamline BL02U1 of the Shanghai Synchrotron Radiation Facility (SSRF). This work was supported by funds from the National Key Research and Development Program of China (2018YFA0507100, 2016YFD0500300 to X.J.), the National Natural Science Foundation of China (81871639 to X.J.), Jiangsu Provincial Major Science and Technology Program (BG2024026 to X.J.), the program for Innovative Talents and Entrepreneur in Jiangsu, the Fundamental Research Funds for the Central Universities and the R&D Program of Guangzhou Laboratory (SRPG22-003 to X.J.). This work was also supported by the Research Grants Council (GRF 17121926, GRF 17119122, CRF C7103-22G, TBRS T11-709/21-N to H.C.), and the InnoHK initiative of the Innovation and Technology Commission of the HKSAR Government.

## Author Contributions

T.L., X.J. and H.C. designed research; T.L., J.T., Y.W., A.W., L.W., Y.W. and J.S. performed research; H.T. contributed new reagents/analytic tools; T.L., C.L. and H.G. analyzed data; T.L., X.J. and H.C. wrote the paper.

## Competing Interest Statement

The authors declare no competing interests.

## Notes

### Competing Interest Statement

The authors have declared no competing interest.

