## Supporting Information for "SARS-CoV-2 Orf6 self-assembly creates a multivalent scaffold for immune evasion"

*Corresponding authors: Hin Chu, Xiaoyun Ji
**Email:** hinchu@hku.hk (H.C.), xiaoyun.ji@nju.edu.cn (X.J.)
These authors contributed equally: Tinghan Li, Lei Wang, Jiayuan Tang

**This PDF file includes:**

Figures S1 to S4
Tables S1

### Figures

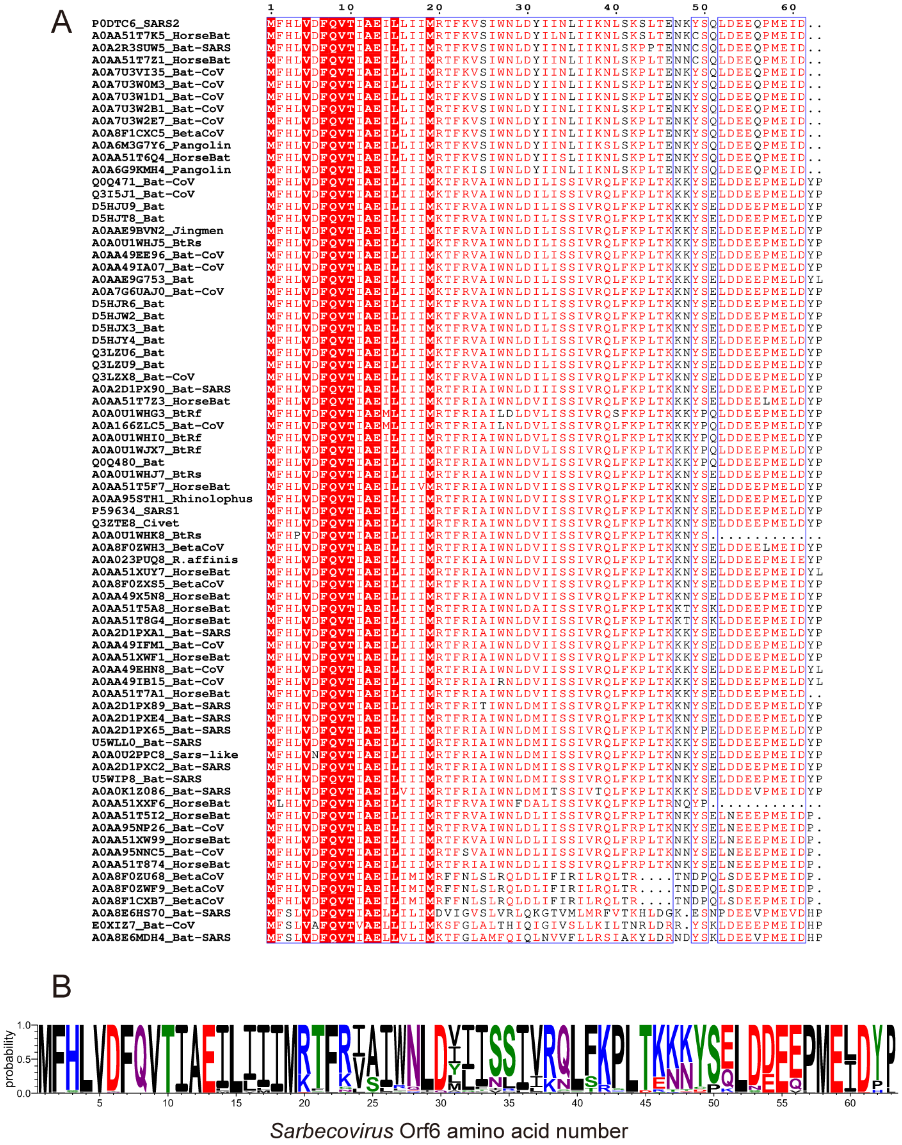

**Fig. S1. Sequence alignment and conservation of the *Sarbecovirus* Orf6 protein.** (A) Amino acid sequence alignment of the Orf6 accessory protein from the *Sarbecovirus* subfamily. (B) Sequence logo showing the conservation of the Orf6 sequence from (A). Amino acid colors are based on their chemical properties: hydrophobic (black), charged (green), neutral (purple), basic (blue), and acidic (red).

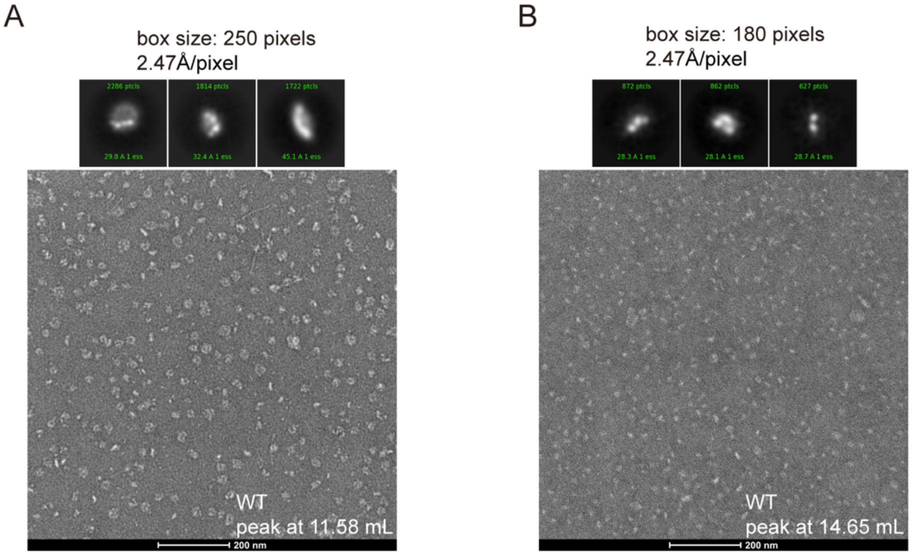

**Fig. S2. Negative-stain electron microscopy analysis of the two SEC peaks of recombinant full-length MBP-Orf6.** Representative negative-stain electron microscopy images of protein fractions collected from the two peaks in the size-exclusion chromatography profile show in Fig. 1E. (A) Protein fraction corresponding to the second peak, eluting at 11.58 mL. (B) Protein fraction corresponding to the third peak, eluting at 14.65 mL.

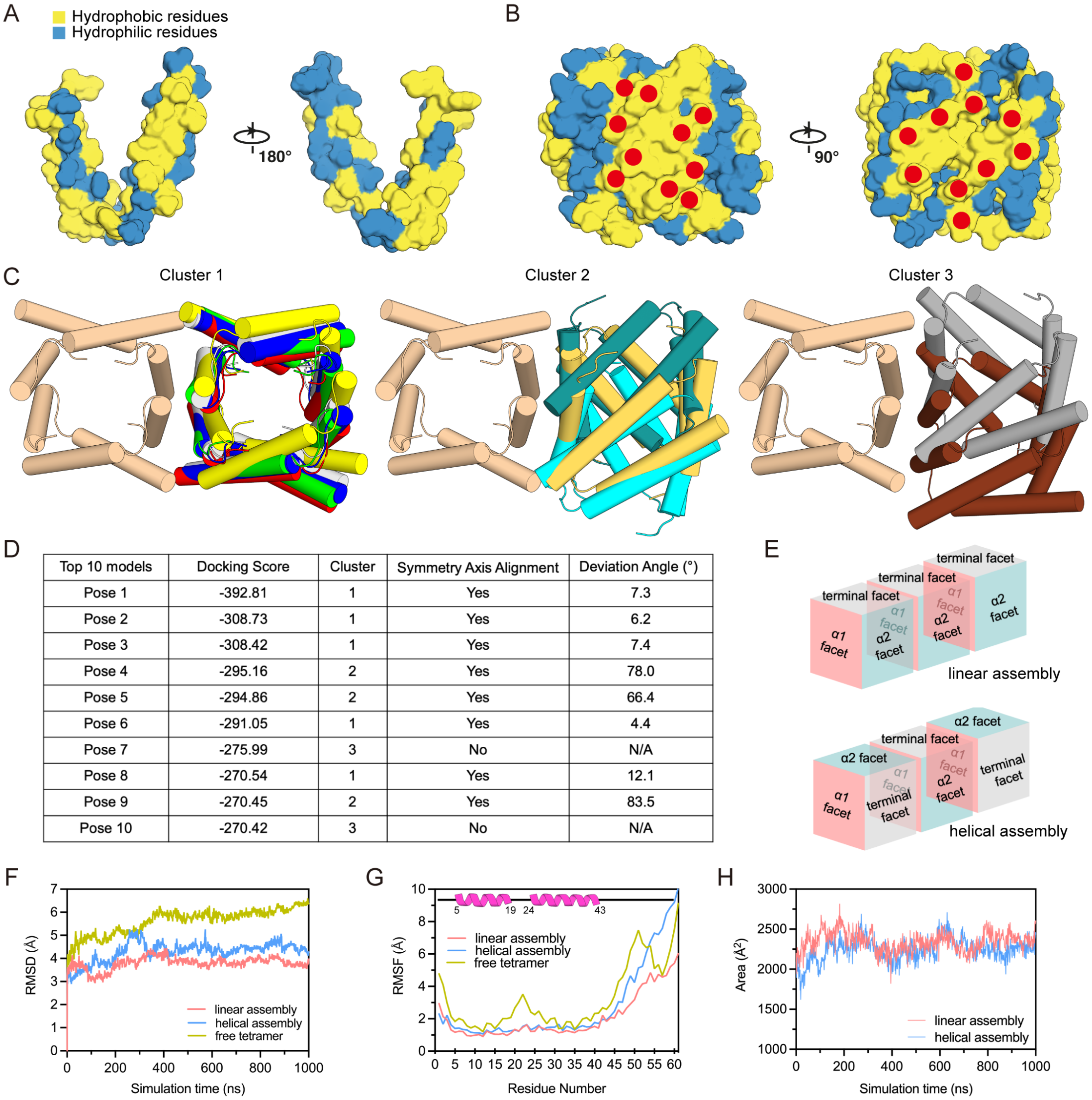

| Top 10 models | Docking Score | Cluster | Symmetry Axis Alignment | Deviation Angle (°) |
| --- | --- | --- | --- | --- |
| Pose 1 | -392.81 | 1 | Yes | 7.3 |
| Pose 2 | -308.73 | 1 | Yes | 6.2 |
| Pose 3 | -308.42 | 1 | Yes | 7.4 |
| Pose 4 | -295.16 | 2 | Yes | 78.0 |
| Pose 5 | -294.86 | 2 | Yes | 66.4 |
| Pose 6 | -291.05 | 1 | Yes | 4.4 |
| Pose 7 | -275.99 | 3 | No | N/A |
| Pose 8 | -270.54 | 1 | Yes | 12.1 |
| Pose 9 | -270.45 | 2 | Yes | 83.5 |
| Pose 10 | -270.42 | 3 | No | N/A |

**Fig. S3. Structural modeling, molecular docking, and molecular dynamics simulations of Orf6 assemblies.** (A) Surface view of the molecular model of Orf6, showing its amphipathic structure. Hydrophilic amino acids are shown in blue, while hydrophobic amino acids are shown in yellow. (B) Surface view of the Orf6 tetramer model, highlighting the hydrophobic regions of the α1 and α2 interfaces. Key hydrophobic residues (F7, I11, I14, I17, I18, I26, L29, I33, I37, L40) are marked with red circles, with hydrophilic amino acids in blue and hydrophobic amino acids in yellow. (C) Molecular docking results of Orf6 based on HDOCK, displaying the top 10 docking poses, categorized by binding mode. (D) Sorting of the top 10 docking results based on docking scores. "Symmetry Axis Alignment" indicates whether the pose aligns with the original model’s symmetry axis, and "Deviation Angle" represents the angular deviation between poses if aligned on the same symmetry axis. (E) Two Orf6 assembly models for molecular dynamics simulations, constructed using three Orf6 tetramers. (F) RMSD (Root Mean Square Deviation) changes of the Cα backbone of residues 1–43 in the core region of the free tetramer, linear and helical tetramer trimer structures over a 1000 ns simulation. For the linear and helical assemblies, the shown RMSD values represent the average of the four chains within the middle tetramer of the trimer. (G) RMSF (Root Mean Square Fluctuation) average values of the Cα backbone residues in the free tetramer, linear and helical tetramer trimer structures. For the linear and helical tetramers, the RMSF values shown correspond to the middle tetramer in the trimer. (H) Changes in tetramer–tetramer contact surface area in the linear and helical assemblies throughout the 1000 ns MD trajectory. The plotted values represent the average of the two contact interfaces within the three-tetramer assembly.

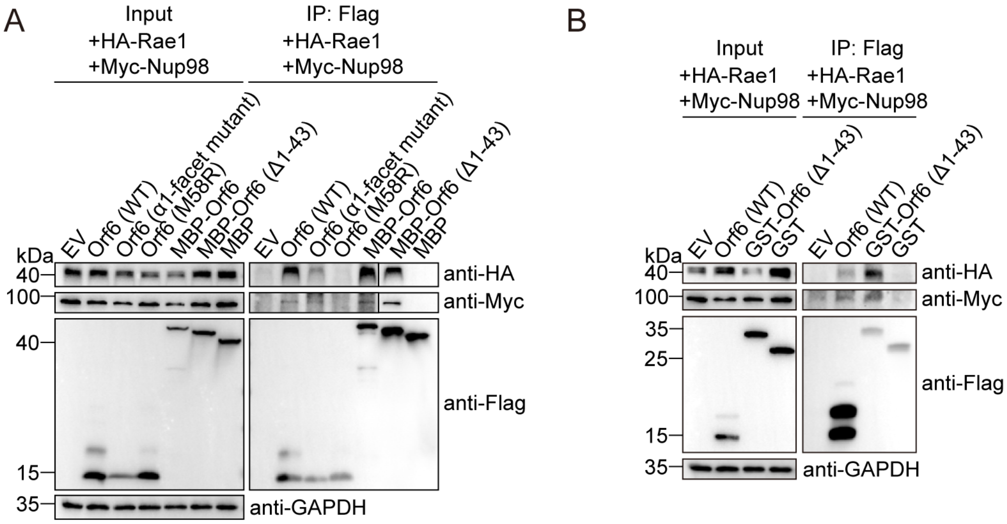

**Fig. S4. Rae1–Nup98 binding by Orf6 assembly variants.** (A) Co-immunoprecipitation (Co-IP) analysis of the interaction between Rae1–Nup98 and Orf6 variants. HEK293T cells were co-transfected with HA-tagged Rae1, Myc-tagged Nup98, wild-type Orf6 or the indicated Orf6 variants, or empty vector (EV). At 48 hours post-transfection, cell lysates were subjected to Co-IP followed by immunoblotting. (B) Co-IP analysis performed as in (A) using wild-type Orf6, GST-Orf6(Δ1–43), or EV.

#### Tables

**Table S1. Data collection and refinement statistics.**

| Data collection | SARS-CoV-2 Orf6[a] |
| --- | --- |
| **Data Collection** | |
| Wavelength (Å) | 0.979152 |
| Space group | $P2_1$ |
| Cell dimensions | |
| a, b, c (Å) | 110.572, 131.846, 152.701 |
| α, β, γ (°) | 90.0, 110.405, 90.0 |
| Resolution range* (Å) | 103.63–3.09 (3.34–3.09) |
| Unique reflections | 46,335 (2,318) |
| Completeness, ellipsoidal (%) | 93.3 (67.4) |
| Completeness, spherical (%) | 61.6 (14.8) |
| Redundancy | 3.3 (3.2) |
| $I/\sigma I$ | 6.2 (1.4) |
| CC1/2 | 0.993 (0.541) |
| $R_{merge}$ | 0.109 (0.696) |
| $R_{meas}$ | 0.131 (0.840) |
| $R_{pim}$ | 0.072 (0.465) |
| **Refinement** | |
| Resolution range (Å) | 27.90–3.45 (3.57–3.45) |
| No. reflections used in refinement | 42033 (2241) |
| No. of reflections (working/test) | 40000/2033 |
| Completeness for refinement range (%) | 77.48 (41.47) |
| $R_{work}/R_{free}$ | 0.265/0.291 |
| Number of atoms | |
| Macromolecules | 24337 |
| Ligands | 309 |
| Water | 0 |
| B-factors | |
| Macromolecules | 88.66 |
| Ligands | 67.02 |
| r.m.s. deviations | |
| Bond lengths (Å) | 0.003 |
| Bond angles (°) | 0.65 |
| Ramachandran favored (%) | 97.18 |
| Ramachandran allowed (%) | 2.72 |

Single crystal was used for each data collection and structure determination. Numbers in the parentheses are for the highest resolution shell.

[a]Diffraction data were processed with autoPROC/XDS and subjected to anisotropic analysis and truncation using STARANISO. Completeness values are reported for the anisotropically truncated dataset. Refinement was performed using data to 3.45 Å.
